# Patient rankings by T-cell abundance and CD8 fraction across CITE-seq and CODEX in melanoma

**DOI:** 10.64898/2026.12.28.777200

**Authors:** Polina Shirokikh, Gaukhar M. Yusubalieva, Mikhail Raiko

## Abstract

When two assays rank patients similarly by T-cell abundance, how well do they agree on CD8 composition? We reanalyzed published annotations from CITE-seq of dissociated in-transit melanoma metastases and CODEX imaging of tissue sections. Sixteen patients had both assays. One suspension had no profiles labeled as T cells, leaving 15 patients for comparison across four fractions. We defined typed T cells as those labeled CD4, CD8 or regulatory. The assays agreed on which patient had the higher T-cell fraction among all records in 82 of 105 pairs (Spearman *ρ* = 0.70). For CD8 among typed T cells, they agreed in 41 of the same 105 pairs (*ρ* = −0.21). Each patient contributed to multiple pairs. The paired difference in correlations was 0.91 (95% bootstrap interval 0.35 to 1.43). For CD8 among typed T cells, the mean absolute difference between assays was 22.97 percentage points (95% bootstrap interval 14.49 to 32.88). We matched specimens by patient but could not verify that they came from the same lesion. In a separate blood cohort, switching from flow cytometry of mononuclear cells to mass cytometry of granulocyte-depleted blood changed which of two computational estimates was closer for 31 of 55 participants. These exploratory findings support validating the specific fraction used to rank patients and reporting how specimens and denominators were chosen.

## Introduction

A tumor rich in T cells may still have a small proportion of CD8 cells within that population. Consider a sample of 100 cells, six of them CD8 and four CD4. T cells make up 10% of the sample, and CD8 cells account for 60% of typed T cells. Losing two CD4 cells during processing would raise the CD8 share to 75% without changing the CD8 count.

Cellular indexing of transcriptomes and epitopes by sequencing (CITE-seq) measures transcripts and antibody tags in dissociated cells [1]. Co-detection by indexing (CODEX) identifies cells in tissue sections by multiplexed imaging [2]. In their comparison of these assays in in-transit melanoma, Bai and colleagues treated the analysis of finer T-cell subtypes as exploratory [3]. In a separate melanoma cohort, Halse and colleagues found that the correlation between flow cytometry and multiplex immunohistochemistry varied by T-cell subset [4].

Using the annotations deposited by Bai et al. [5], we compared four cell fractions in the same patients. We assessed patient rankings and numerical differences separately because a uniform shift changes every estimate while preserving the order of patients [6]. We then used the COMBAT blood atlas [7] to ask how often the choice of cytometry assay determined which of two fixed estimates came closer to the measured CD8 fraction.

## Results

### Patient rankings depended on the fraction measured

The melanoma archive contained CITE-seq profiles for 24 patients and CODEX images for 18. Sixteen patients had both. In one suspension, none of the 4,057 profiles carried a T-cell label. The total T-cell fraction was therefore zero, leaving the CD8 fraction among typed T cells undefined. We compared all four fractions in the remaining 15 patients (Table 1).

**Table 1.** Cross-assay comparison of four fractions in the same 15 patients.

| **Fraction** | ***ρ* (95% interval)** | **Pairs** | **Mean gap** | **Median gap** |
|---|---|---|---|---|
| All T / all cells | 0.700 (0.23 to 0.93) | 82 | 6.38 | 2.40 |
| Typed T / all cells | 0.696 (0.20 to 0.95) | 82 | 6.73 | 3.06 |
| CD8 / all cells | 0.325 (−0.28 to 0.79) | 62 | 5.03 | 1.86 |
| CD8 / typed T | −0.211 (−0.79 to 0.38) | 41 | 22.97 | 16.38 |

The pairs column gives the number of concordant rankings among 105 comparisons of the same 15 patients. Intervals are bootstrap percentiles for Spearman’s *ρ*. Gaps are absolute differences in percentage points. The four fractions span different ranges.

For the total T-cell fraction, we found *ρ* = 0.52 in all 16 patients and *ρ* = 0.70 in the 15 with evaluable CD8 fractions. Bai et al. [3] reported a correlation of 0.70 in Fig. S8G. The legend lists 16 matched patient–time point units. We could not determine why our estimate for all 16 differed from theirs. For CD8 among typed T cells in the 15 evaluable patients, *ρ* was −0.21 (Fig. 1). Subtracting this correlation from that for total T-cell abundance gave a paired difference of 0.91 (95% bootstrap interval 0.35 to 1.43).

**Figure 1.**
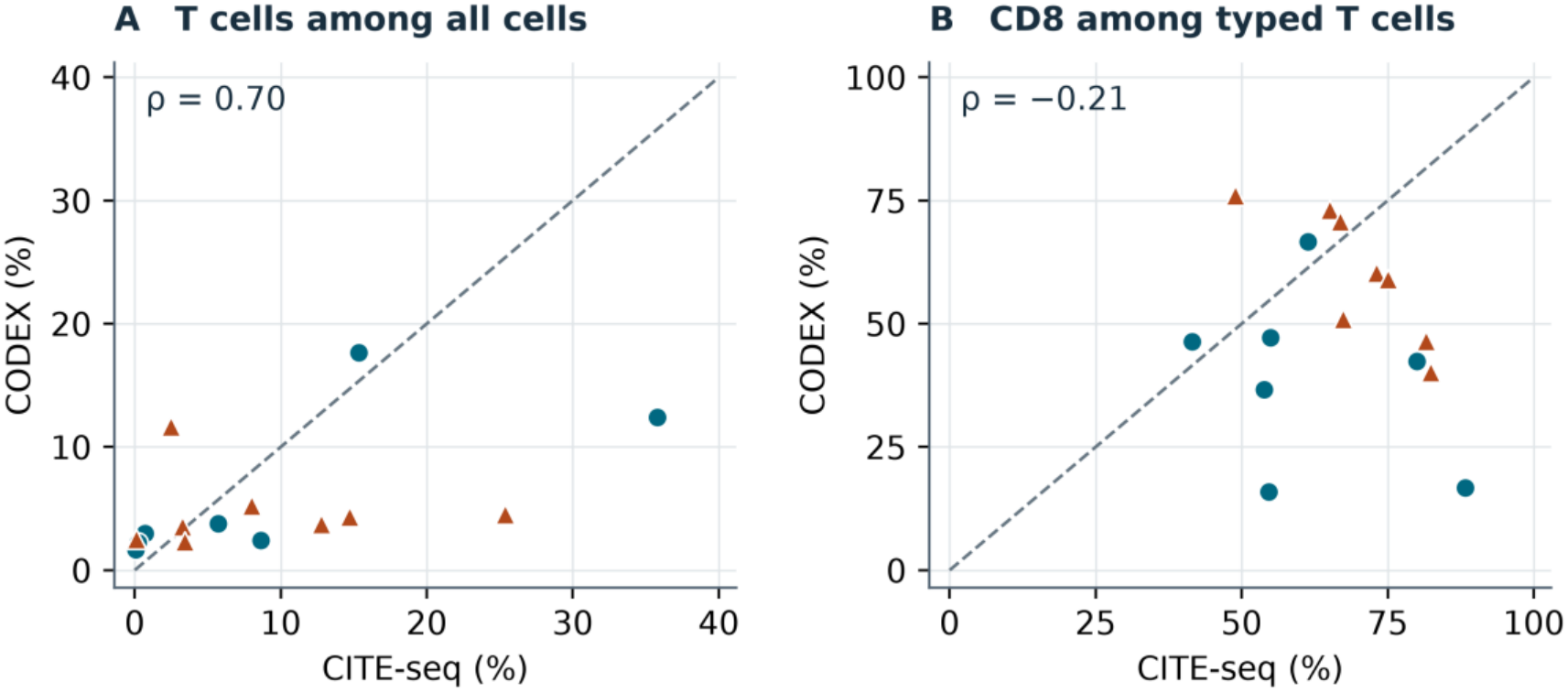
Paired measurements in patients with in-transit melanoma. Blue circles denote the seven patients sampled before treatment and orange triangles the eight sampled at progression. The dashed lines mark equal percentages. The denominator includes all retained records in panel A and CD4, CD8 and regulatory T cells in panel B. The panels use different axis ranges. Some points overlap.

### How much did the denominator matter?

With all records in the denominator, restricting the numerator to typed T cells changed the correlation from 0.700 to 0.696. For CD8 counts, the correlation was 0.325 when we divided by all records and −0.211 when we divided by typed T cells. The paired 95% bootstrap interval for the difference of 0.54 ranged from −0.25 to 1.21. We therefore cannot attribute the larger contrast between total T-cell abundance and CD8 composition to the denominator alone.

We also compared patients within the same treatment period and response group. Of 39 such pairs, the assays agreed on which patient had the higher total T-cell fraction in 25 and the higher CD8 fraction among typed T cells in nine.

### Differences persisted across counting rules

For CD8 among typed T cells, the mean signed difference between assays (CITE-seq minus CODEX) was 16.39 percentage points. The mean absolute difference was 22.97 points (95% bootstrap interval 14.49 to 32.88) and the median absolute difference was 16.38. In the patient with the largest discrepancy, CD8 cells accounted for 278 of 315 typed T-cell profiles in suspension (88.25%) and 280 of 1,676 typed T-cell objects in the section (16.71%). The two counts describe distinct sets of cells.

When we omitted each patient in turn, the mean absolute gap ranged from 19.50 to 24.33 points. Suspensions contained 4 to 784 typed T cells and sections contained 1,676 to 19,999. Only six patients met the most stringent cell count threshold (Table 2). In one section, 348,320 of 374,743 records shared coordinates with at least one other record. We kept all deposited rows in the main analysis and repeated the comparison without that patient.

**Table 2.** Sensitivity of the CD8 fraction to cell counts and annotation rules.

| **Rule** | **Patients** | ***ρ*** | **Mean gap (points)** |
|---|---|---|---|
| At least 20 typed T cells | 12 | −0.25 | 22.81 |
| At least 50 typed T cells | 10 | −0.12 | 22.62 |
| At least 100 typed T cells | 6 | −0.14 | 28.94 |
| Exclude regulatory T cells | 15 | −0.26 | 29.13 |
| Exclude ambiguous CD4 labels in sections | 15 | −0.15 | 20.64 |
| Include all T cells in sections | 15 | −0.07 | 26.68 |
| Omit the section with repeated coordinates | 14 | −0.13 | 21.93 |

Each row varies a single counting rule. Minimum counts apply to both assays. Gaps are absolute differences in percentage points. The fourth row excludes regulatory T cells from both assays.

### Did matching by patient narrow the gap?

For seven of 15 patients, the absolute gap in CD8 fraction was smaller for their own section than the average gap for other sections in the same clinical group. Across patients, the mean absolute gap was 22.97 points for matched sections and 20.11 points for alternative sections. We reused sections across patients, so this comparison is descriptive.

### Which algorithm came closer to the blood measurements?

Both G2.25 and G47 estimate the CD8 percentage among cells they classify as CD4 or CD8 from CITE-seq data. We compared their fixed outputs in the 55 COMBAT participants with both estimates and both cytometry preparations. G47 gave the lower estimate in every case, by an average of 1.96 percentage points. Flow cytometry of peripheral blood mononuclear cells gave lower values than mass cytometry of granulocyte-depleted blood in 49 participants. The mean absolute difference between measurements was 5.75 points.

G47 came closer to flow cytometry in 50 participants and to mass cytometry in 23 (Table 3). For 31 of 55 participants (56.4%, 95% bootstrap interval 43.6% to 69.1%), the closer estimate changed with the comparator. Of these, 29 switched from G47 to G2.25 and two switched in the opposite direction (Fig. 2). In 17 of the 31 cases, the absolute gaps differed by more than one point for both comparators.

**Figure 2.**
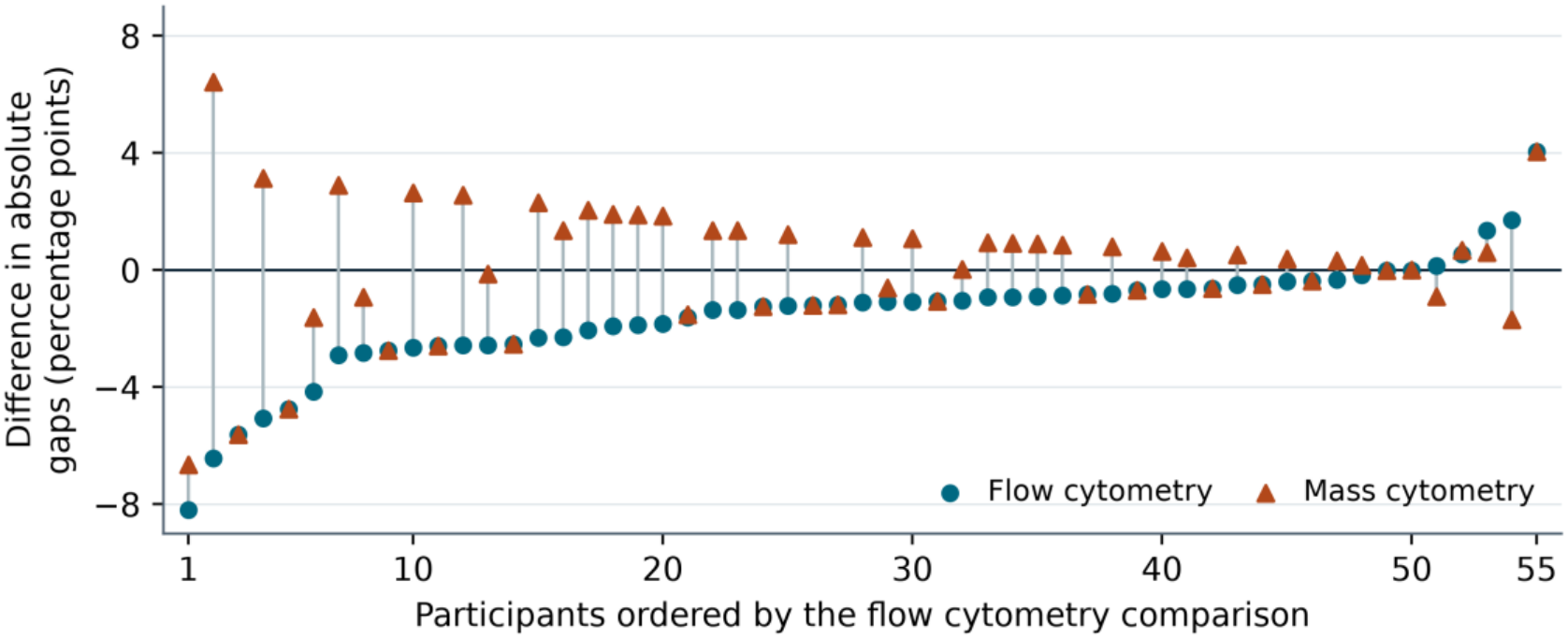
Paired comparisons for 55 participants. Each line connects the differences in absolute gap (G47 minus G2.25) for the two cytometry assays. Negative values favor G47 and positive values favor G2.25. A line crosses zero when the closer estimate changes. Symbols may overlap.

**Table 3.** Mean absolute gaps from cytometry estimates in 55 participants.

| **Comparator** | **G2.25** | **G47** | **G47 − G2.25 (95% interval)** | **G47 closer** |
|---|---|---|---|---|
| Flow cytometry | 5.18 | 3.64 | −1.54 (−2.05 to −1.04) | 50 of 55 |
| Depleted blood, mass | 3.19 | 3.32 | 0.14 (−0.46 to 0.70) | 23 of 55 |
| Depleted blood, labels | 3.43 | 3.19 | −0.24 (−0.80 to 0.28) | 26 of 55 |
| Whole blood, mass | 3.45 | 3.28 | −0.17 (−0.83 to 0.47) | 27 of 55 |

Gaps and paired differences in means are in percentage points. We resampled participants to obtain the intervals and calculated differences from unrounded values. Rows 2 and 3 apply different classification rules to the same events.

In a post hoc analysis, we lowered each G2.25 estimate by the median decrease in the other 54 participants. The mean absolute gap from flow cytometry fell from 5.18 to 4.14 points. Without changing any cell labels, we thus reproduced about two thirds of the reduction to 3.64 points seen with G47. For mass cytometry, the mean absolute gap rose to 3.35 points. The interval for the original difference in mean absolute gaps from mass cytometry included zero.

## Discussion

In this melanoma cohort, the two assays agreed more often on patient rankings by total T-cell fraction than on rankings by CD8 share among typed T cells. In blood, the closer of two estimates often depended on which cytometry assay we chose.

Among 15 patients with in-transit melanoma, CITE-seq and CODEX ranked 82 of 105 pairs consistently by total T-cell fraction and only 41 by CD8 fraction among typed T cells. The interval for the CD8 correlation crossed zero, leaving the direction of association uncertain. Halse et al. [4] reported a positive correlation for CD8 percentages in metastatic melanoma using flow cytometry and multiplex immunohistochemistry.

### What the fractions measure

A high overall CD8 fraction can reflect an abundance of T cells, a large CD8 share within that population, or both. For the same CD8 numerator, the correlation was 0.325 with all cells in the denominator and −0.211 with typed T cells. The paired interval for the difference included zero.

For CD8 among typed T cells, CITE-seq estimates exceeded CODEX estimates by 16.39 percentage points on average. The mean absolute gap was 22.97 points for matched sections and 20.11 for other patients’ sections in the same clinical group. This descriptive comparison reused sections. Samples from one patient may have come from different lesions. We pooled tumor, margin and stroma in CODEX. In suspensions, dissociation can affect cell recovery [8]. The labels alone cannot separate the effects of sampling and processing from those of image segmentation or annotation.

### What a comparator can establish

In COMBAT, both algorithms tracked the rankings from each cytometry assay closely (*ρ* = 0.947 to 0.971). Yet for 31 of 55 participants, the closer estimate changed when we switched from flow to mass cytometry. G47 always gave the lower estimate, so it was closer whenever the cytometry value fell below the midpoint between estimates.

Flow cytometry and CITE-seq used aliquots of the same mononuclear cell sample [7]. Mass cytometry used separately processed, granulocyte-depleted blood. Flow cytometry gave lower values in 49 of 55 participants. Preparation, gating and instrument varied together, so we could not isolate their effects. In a post hoc analysis, lowering G2.25 estimates without changing cell labels reproduced about two thirds of G47’s reduction in mean absolute gap from flow cytometry. These comparisons cannot establish cell-level accuracy or performance in melanoma.

### Limitations and implications for study design

We selected the melanoma comparison after examining the data. The cohort was small, and some suspensions contained few typed T cells. Imaging replicate sections from several regions of each lesion could help quantify spatial variation. CITE-seq and flow cytometry on aliquots from a single suspension could assess agreement within that sample.

Studies should validate the fraction used to rank patients, report numerator and denominator counts and state how many patients could not be evaluated. Algorithm comparisons should assess ranks and numerical differences separately [6] and test how the choice of comparator affects the findings. Whether CD8 composition predicts response to treatment or tracks change over time remains open.

## Methods

### Melanoma samples and annotation rules

We linked the patient identifiers in Table S1 of Bai et al. [3] to both assay files and checked the treatment period and response group for each patient. We treated *Resistant* and *Resistance* as equivalent labels. Of the 16 patients, seven were sampled before treatment and nine at progression. The 15 evaluable patients included seven sampled before treatment (five classified as responsive and two as resistant) and eight at progression. These patients contributed 44,962 CITE-seq profiles, including 2,390 typed T cells, and 3,093,459 CODEX records, including 117,299 typed T cells. We pooled records for each patient within each assay, combining tumor, margin and stroma in CODEX.

We retained the annotations assigned by the original investigators. *All cells* refers to retained CITE-seq profiles or to records of segmented objects in CODEX. We grouped CD4_T, CD8_T and Treg in CITE-seq and T_cell_CD4, T_cell_CD8 and T_reg in CODEX as typed T cells. We counted each regulatory T cell once. The total T-cell count also included T_cell_other in CODEX. For the 13 T-cell subtypes across the 18 CODEX samples, all 234 counts matched Table S9 [3].

Within each assay, we expressed the total T, typed T and CD8 counts as fractions of all records. For the fourth fraction, we divided the CD8 count by the typed T-cell count. We multiplied each ratio by 100 and left it undefined if the denominator was zero. In separate sensitivity analyses we excluded regulatory T cells from both assays, removed two CODEX subgroups with nonspecific labels (T_HLA.DR_TIGIT and T_CD39_TIGIT) from the CD4 group, or included all other T cells in the section denominator. We also varied the minimum cell count and repeated the analysis without the section containing repeated coordinates.

### Paired comparisons and uncertainty

We calculated Spearman correlations, assigning average ranks to ties. For each unordered patient pair, we recorded whether the two assays gave the higher fraction to the same patient. There were no ties in the observed pairs. We repeated the count within groups defined by treatment period and response. For each patient, we subtracted the CODEX value from the CITE-seq value. We gave each patient equal weight when summarizing the signed and absolute differences.

We drew 20,000 bootstrap samples of 15 patients with replacement. Each patient’s data from both assays and all four fractions stayed together. In each sample, we recalculated ranks, differences between correlations and mean absolute gaps. We used the 2.5th and 97.5th percentiles as interval limits. These intervals describe sampling variability given the observed data and the analysis choices. They do not account for our choice of question after we had examined the data.

For each eligible suspension, we also calculated the absolute gap from every other section in the same treatment period and response group. We first averaged these gaps for each suspension and then averaged the results across the 15 suspensions. All 16 sections were eligible as alternatives, including the one paired with the suspension that had no T-cell labels.

### Blood samples and fixed estimates

Of the 97 participants in the COMBAT CITE-seq composition table [7], 94 had a linked T-cell flow cytometry file. We excluded one participant because we had examined values from another visit. Both algorithms returned estimates for the same 91 of the remaining 93 participants. We required exact registry code matches for mass cytometry specimens from the same blood draw. Of the 93 participants, 58 had a match for granulocyte-depleted blood and 69 for whole blood. We retained 55 participants with both matches, a stored flow cytometry estimate and both algorithm outputs. This group included patients with COVID-19 (*n* = 38) or sepsis (*n* = 10) and healthy volunteers (*n* = 7).

We used fixed outputs from two research algorithms developed for this project. Both used raw RNA and antibody counts from the COMBAT expression atlas. G2.25 identified T cells from RNA and CD3 protein and set CD4 and CD8 thresholds in protein-defined T cells. G47 used 47 genes across the classification steps and set thresholds in the cells it classified as T cells. Both algorithms applied Otsu’s method [9] to log-transformed antibody counts (log(1 + *x*)), checked separation against RNA-defined groups and assigned cells with a single high CD4 or CD8 signal. When both signals were low, G2.25 used a 120-gene RNA score in eligible cells. G47 required detection of exactly one of the transcripts *CD4* and *CD8B*. We excluded unresolved cells from 100 × CD8/(CD4 + CD8).

### Cytometry measurements and offset analysis

In COMBAT, the investigators used aliquots of the same peripheral blood mononuclear cell sample for flow cytometry and CITE-seq [7]. We used the archived FlowJo counts of CD4 and CD8 cells. The gates selected live CD3-positive singlets and excluded γδ T cells, invariant natural killer T cells and mucosal-associated invariant T cells.

Mass cytometry used whole blood processed separately. We used the transformed intensities (exprs) as deposited. For each granulocyte-depleted sample, we applied Otsu’s method first to CD3 and then separately to CD4 and CD8 among CD3-high events. The ratio included only events with a high signal for exactly one of CD4 and CD8. For the depleted preparation, we also computed the ratio from the deposited CD4 and CD8 labels. We repeated the thresholding procedure in the nondepleted preparation.

For each comparator *r*, we calculated |G47 − *r*| − |G2.25 − *r*| in percentage points. We counted a switch when this difference had opposite signs for the two primary comparators. We resampled the 55 participants with replacement 10,000 times to obtain percentile intervals for the mean differences and the proportion of participants who switched. We had observed the switches before this reanalysis. After noting that G47 estimates were consistently lower, we adjusted each G2.25 estimate by adding the median difference (G47 minus G2.25) in the other 54 participants. We restricted adjusted values to 0–100%. This adjustment used no cytometry measurements. We also calculated Spearman correlations with each primary comparator.

## Data and code availability

Bai et al. [3] deposited the melanoma data in Mendeley Data [5]. We used the files cell_metadata.csv and codex_ITM_deposit.h5ad. The COMBAT Consortium [7] deposited the blood data in Zenodo (doi:10.5281/zenodo.6120249).

Our Zenodo archive (doi:10.5281/zenodo.25633631) contains the analysis code, fixed classifier parameters and derived cell counts. The scripts reproduce the comparisons and figures and check the melanoma counts against the published annotations and Tables S1 and S9. For COMBAT, they classify cells from raw RNA and antibody counts, match specimens across assays and repeat the mass cytometry analysis. The main comparison uses archived FlowJo counts. An optional check reapplies the gates to raw flow cytometry events.

## Ethics and acknowledgments

We reanalyzed public research data with coded participant identifiers. We recruited no new participants and collected no new specimens. The original studies describe their ethics procedures [3, 7]. We thank the study participants, Bai and colleagues and the COMBAT Consortium for making this work possible.

## Use of artificial intelligence

OpenAI Codex (Astra 6.2 and Astra 6.3) assisted with analysis code, figures, draft proofreading and literature searches.

